# RNA-seq-Assisted Structural Gene Annotation of an Existing Okra Genome Assembly: A Predicted Gene and Protein Sequence Resource

**DOI:** 10.64898/2026.12.19.775400

**Authors:** Sharmila Sri B, Lavanya Bharathi, Arun Viswanathan, P. A. Abhinand

**Affiliations:** Department of Bioinformatics, Sri Ramachandra Faculty of Engineering and Technology (SRET), Sri Ramachandra Institute of Higher Education and Research (DU), Porur, Chennai, Tamil Nadu, India; Department of Biotechnology, Sri Ramachandra Faculty of Biomedical Sciences and Technology (SRFBMS&T), Sri Ramachandra Institute of Higher Education and Research (DU), Porur, Chennai, Tamil Nadu, India

**Keywords:** Abelmoschus esculentus, genome annotation, RNA-seq, BRAKER3, gene prediction, predicted proteome, structural annotation, plant genomics

## Abstract

Okra (Abelmoschus esculentus L.) is an economically important vegetable crop; however, the availability of comprehensive and accessible gene annotation resources remains an important consideration for downstream genomic and molecular research. Although a reference genome assembly is available in public databases, the corresponding structural gene annotation and predicted protein sequence resources were not available in the genome record used in this study. Therefore, the present work aimed to develop an RNA-seq-supported gene annotation resource for the existing okra genome assembly. The publicly available okra genome assembly WUR_AEscu_1 (GCA_035048815.1) was retrieved from the National Center for Biotechnology Information (NCBI) and evaluated using BUSCO. Repetitive elements were identified using RepeatModeler and subsequently masked using RepeatMasker. RNA-seq reads obtained from virus-associated okra samples were processed and aligned to the reference genome using STAR to provide transcriptomic evidence for gene prediction. BRAKER3 was employed for evidence-supported structural gene annotation. The resulting gene models were processed using gffread to generate predicted coding DNA sequences (CDS) and protein sequences. The resulting annotation resource comprises 118,224 predicted gene models, 194,565 CDS sequences, and 194,565 predicted protein sequences across 74 scaffolds. A total of 64,003 genes (54.1%) were represented by more than one transcript, with a maximum of 24 transcripts per gene. The completeness of the genome assembly was assessed using BUSCO, which identified 99.0% complete BUSCOs (C:99.0% [S:10.2%,D:88.8%], F:0.1%, M:0.9%, n:1614), comprising 10.2% single-copy and 88.8% duplicated BUSCOs, with 0.1% fragmented and 0.9% missing BUSCOs. This study provides a reusable structural gene annotation resource and corresponding predicted protein and coding sequence datasets for an existing okra genome assembly. The resource is intended to support future genomic, comparative, transcriptomic and molecular investigations in okra.

## 1. Introduction

Okra (Abelmoschus esculentus L.), commonly known as lady’s finger, is an economically important vegetable crop cultivated in tropical and subtropical regions. The crop is valued for its nutritional properties and agricultural importance. Understanding its genomic organization and gene repertoire is essential for investigating biological processes, genetic diversity, stress responses and molecular mechanisms associated with important agronomic traits (1).

The availability of a reference genome assembly provides an important foundation for genomic research. However, a genome assembly without corresponding structural gene annotation limits the direct identification and interpretation of gene models and their predicted coding sequences. Gene annotation is therefore an essential step in converting genomic sequence information into biologically interpretable resources (1, 13).

Structural gene annotation involves identifying genomic regions corresponding to potential genes, including exon–intron organization, transcript structures and coding sequences. Computational gene prediction can be improved through the integration of transcriptomic evidence, which provides information about RNA sequences observed in biological samples. RNA-seq-assisted annotation approaches can support the identification of gene structures and improve the evidence available for computational gene prediction (9, 11).

Repetitive elements are another important component of plant genomes. Their identification and masking are necessary considerations during gene prediction because repetitive regions can complicate the identification of protein-coding genes and may contribute to spurious gene models. Repeat identification and masking can therefore be integrated into genome annotation workflows before evidence-supported gene prediction (4, 5).

In the present study, an existing publicly available okra genome assembly was used to develop a structural gene annotation resource (1, 14). The assembly was evaluated using Benchmarking Universal Single-Copy Orthologs (BUSCO) (3), followed by repeat identification using RepeatModeler (4) and repeat masking using RepeatMasker (5). RNA-seq evidence from virus-associated okra samples was incorporated into a gene prediction workflow using STAR (9) and BRAKER3 (11).

The primary objective was to generate a set of predicted gene models and their corresponding coding DNA and protein sequences, thereby providing an additional genomic resource for the research community. The resulting files are intended to facilitate subsequent functional characterization, comparative genomics, molecular studies and other downstream investigations involving okra (1).

## 2. Materials and Methods

### 2.1. Retrieval of the reference genome assembly

The publicly available okra reference genome assembly was retrieved from the National Center for Biotechnology Information (NCBI) (14). The assembly used was WUR_AEscu_1 (NCBI assembly-GCA_035048815.1), submitted by the Okra Genome Consortium (January 2024) (1, 14). The WGS master record is JAUCBN010000001.1, and the specific Super-Scaffold used in this analysis was JAUCBN010000001.1 (Super-Scaffold_1). The assembly is haplotype-resolved and was used as the reference genomic sequence for all subsequent analyses (1, 14).

The retrieved genome FASTA file was examined to determine the number of scaffolds, total assembly length and sequence characteristics (14). It is important to note that the present study did not generate a new genome assembly. Instead, the existing genome assembly was used as the reference for developing a corresponding structural gene annotation resource (1, 14).

### 2.2. Genome completeness assessment

Genome completeness was assessed using Benchmarking Universal Single-Copy Orthologs (BUSCO), version 5.8.0 (Galaxy Version 5.8.0+galaxy2) (2, 3), in euk_genome_aug mode with the embryophyta_odb10 lineage dataset (1,614 BUSCOs) and Augustus as the gene predictor (3, 12). BUSCO was run on the okra genome FASTA with an E-value cutoff of 0.001, and the short summary output was used to evaluate complete, duplicated, fragmented and missing BUSCOs. BUSCO evaluates the presence of conserved orthologous genes and provides estimates of genome completeness based on complete, single-copy, duplicated, fragmented and missing BUSCO groups (3).

### 2.3. Identification of repetitive elements

Repetitive elements within the okra genome assembly were identified de novo using RepeatModeler (Galaxy Version 2.0.5+galaxy0) (2, 4) with the okra genome FASTA as input. The resulting consensus repeat library was used by RepeatMasker (Galaxy Version 4.1.5+galaxy0) (2, 5) to screen the genome for interspersed repeats and low-complexity regions. RepeatMasker was run with the RepeatModeler consensus library, a cutoff score of 225, soft-masking enabled, GFF repeat annotation output enabled, and N-stretches ignored when computing statistics. Soft masking was performed to identify repetitive genomic regions while retaining the underlying nucleotide sequence information (5). The resulting soft-masked genome was used as the reference input for subsequent gene prediction (4, 5).

### 2.4. RNA-seq data and read processing

RNA-seq datasets associated with virus-infected okra samples were obtained from NCBI BioProject PRJNA929665, which contains 24 samples from okra plants at 0, 1, 3 and 5 days post-inoculation with yellow vein mosaic virus (three replicates each of resistant and susceptible species). For this analysis, only the 12 okra samples were used.

Raw reads were assessed with FastQC (Galaxy Version 0.74+galaxy1) (2, 6) for each of the 12 samples independently. Reads were then trimmed with Trimmomatic (Galaxy Version 0.39+galaxy2) (2, 7) in paired-end collection mode using TruSeq3 paired-end adapters (MiSeq/HiSeq). The ILLUMINACLIP step was enabled with a maximum mismatch count of 2, palindrome match accuracy of 30, simple match accuracy of 10, and minimum adapter length of 8; both reads were retained (7). Trimming operations included SLIDINGWINDOW (window size 4, average quality 20), LEADING (quality 3), TRAILING (quality 3), and MINLEN (36) (7). A trimlog was generated. Post-trimming quality was re-assessed with FastQC using the same parameters on the trimmed reads for each sample (6).

The processed paired-end reads were used as transcriptomic evidence for subsequent genomic alignment and gene prediction (9, 11). The RNA-seq data were used to provide transcript-level evidence for structural annotation (11). The present study did not aim to establish infection-induced differential gene expression or to identify proteins expressed exclusively under viral infection conditions.

### 2.5. Viral reference screening of RNA-seq reads

To screen for reads potentially originating from begomovirus sequences, four begomovirus genomes were downloaded from NCBI and concatenated into a single viral_combined.fasta reference using Concatenate multiple datasets or collections (Galaxy Version 1.0.0) (2):

- Okra enation leaf curl virus (GCF_001866875.1)
- Okra yellow vein mosaic virus (GCF_000840545.1)
- Okra enation leaf curl virus [India:Sonipat EL10:2006] (GCA_031774375.1)
- Okra enation leaf curl virus [India:Munthal EL37:2006] (GCF_000887915.1)

Trimmed paired-end reads from each sample were mapped to the combined viral reference with Bowtie2 (Galaxy Version 2.5.5+galaxy0) (2, 8) in paired-end collection mode using default/simple settings and a history-based reference index (8). Unmapped (non-viral) reads were retained with Samtools view (Galaxy Version 1.22+galaxy2) (2, 10) using flags requiring both reads to be unmapped (read unmapped and mate unmapped), with output in BAM format (10). The filtered BAM files were converted back to paired-end FASTQ files with SamToFastq (Galaxy Version 3.1.1.0) (2), with re-reversal of negative-strand bases and qualities enabled and lenient validation stringency. This produced forward and reverse FASTQ files for each of the 12 samples for downstream plant genome alignment.

The combined viral FASTA represented a collection of reference sequences used for computational read screening and did not represent a newly assembled or experimentally confirmed coinfecting viral genome.

### 2.6. Alignment of RNA-seq reads to the okra genome

The viral-filtered paired-end reads were aligned to the okra reference genome using RNA STAR (Galaxy Version 2.7.11b+galaxy0) (2, 9) in paired-end mode with a history-based reference genome (Okra_genome.fasta) (14). STAR was run without a GTF annotation (without-gtf), with basic two-pass mapping enabled for novel splice junction discovery, SA pre-indexing string length 14, and default alignment/seed parameters (9). BAM outputs included NH, HI, AS, nM, NM, MD and XS tags, with one-based HI values, primary flag set to OneBestScore, MAPQ 60 for unique mappers, and WASP filtering activated (9). Coverage/wiggle output was disabled.

STAR was run per sample; the 12 STAR BAM files were then merged with Samtools merge (Galaxy Version 1.22+galaxy1) (2, 10) and sorted with Samtools sort (Galaxy Version 2.0.8) (2, 10). Samtools idxstats was used to report alignment statistics for the sorted BAM file (10). These alignments provided transcriptomic evidence for gene prediction in the okra reference genome (9, 11).

### 2.7. Structural gene prediction using BRAKER3

The soft-masked genome was normalized with NormalizeFasta (Galaxy Version 3.1.1.0) (2) using a line length of 100 and truncation of sequence names at the first whitespace. BRAKER3 (Galaxy Version 3.0.8+galaxy2) (2, 11) was run with the normalized soft-masked genome as the assembly, species name Abelmoschus_esculentus, and the sorted RNA-seq BAM file as RNA-seq evidence for training Augustus/GeneMark (11, 12). The genome was specified as soft-masked (true) (11). BRAKER3 was run with CRF training for Augustus enabled, five optimization rounds, ab initio AUGUSTUS predictions output, CRF parameters enabled, filtering of too-short GeneMark-EX training genes, and output of alternative transcripts based on explicit evidence from hints enabled (11, 12). The resulting annotation output contained predicted gene models and their associated genomic coordinates and transcript structures. The final gene annotation file was retained in GTF format (11).

### 2.8. Extraction of predicted coding and protein sequences

The BRAKER3 GTF annotation was processed with gffread (Galaxy Version 2.2.1.4+galaxy0) (2, 13) using the soft-masked genome as the reference FASTA. gffread was run to extract spliced CDS sequences for each GFF transcript (-x) and translated protein sequences for each CDS record (-y) (13). No additional filtering, transcript merging or reference-based filtering was applied.

The resulting files included:

- Gene annotation file: GFF3/GTF.
- Predicted coding DNA sequences: CDS FASTA (spliced CDS per transcript).
- Predicted protein sequences: protein FASTA (translation of each CDS record).

The sequences represent computationally predicted products of the annotated gene models(13). No claim of experimental protein-level validation is made in this study. At this stage, the predicted genes and proteins from the unannotated okra genome remain functionally uncharacterized and are designated as hypothetical proteins.

### 2.9. Data organization and resource preparation

The final annotation resource was organized into downloadable files containing the predicted gene annotation, coding DNA sequences and predicted protein sequences.The files were assigned consistent identifiers to maintain correspondence between gene models, coding sequences and predicted protein sequences.

## 3. Results

### 3.1. Reference genome characteristics

The publicly available okra genome assembly WUR_AEscu_1 (GCA_035048815.1) was used as the reference for structural gene annotation.

The assembly comprised 78 sequences (scaffolds) and 182 contigs, with a total assembly length of 1,194,595,883 bp (~1.19 Gb), a scaffold N50 of 18 Mb, a contig N50 of 18 Mb, and 0.046% gaps. The GC content of the assembly was 33.78%. The assembly statistics are summarized in Table 1.

**Table 1.** Reference genome assembly characteristics.

| **Parameter** | **Result** |
|---|---|
| Species | Abelmoschus esculentus |
| Cultivar | Green Star |
| Assembly | WUR_AEscu_1 |
| Assembly accession | GCA_035048815.1 |
| WGS master record | JAUCBN010000001.1 |
| Assembly type | Haploid |
| Number of scaffolds | 78 |
| Number of contigs | 182 |
| Total assembly length | 1,194,595,883 bp (~1.19 Gb) |
| Length excluding N/X runs | 1,194,048,565 bp |
| Percent gaps | 0.046% |
| Scaffold N50 | 18 Mb |
| Contig N50 | 18 Mb |
| GC content | 33.78% |
| Source | NCBI |

### 3.2. Genome completeness assessment

BUSCO assessment using the embryophyta_odb10 lineage dataset (n = 1,614) identified 99.0% complete BUSCO groups. Among these, 10.2% were classified as single-copy and 88.8% as duplicated. Fragmented and missing BUSCO groups accounted for 0.1% and 0.9%, respectively (Figure 2; Table 2).

**Figure 1.**
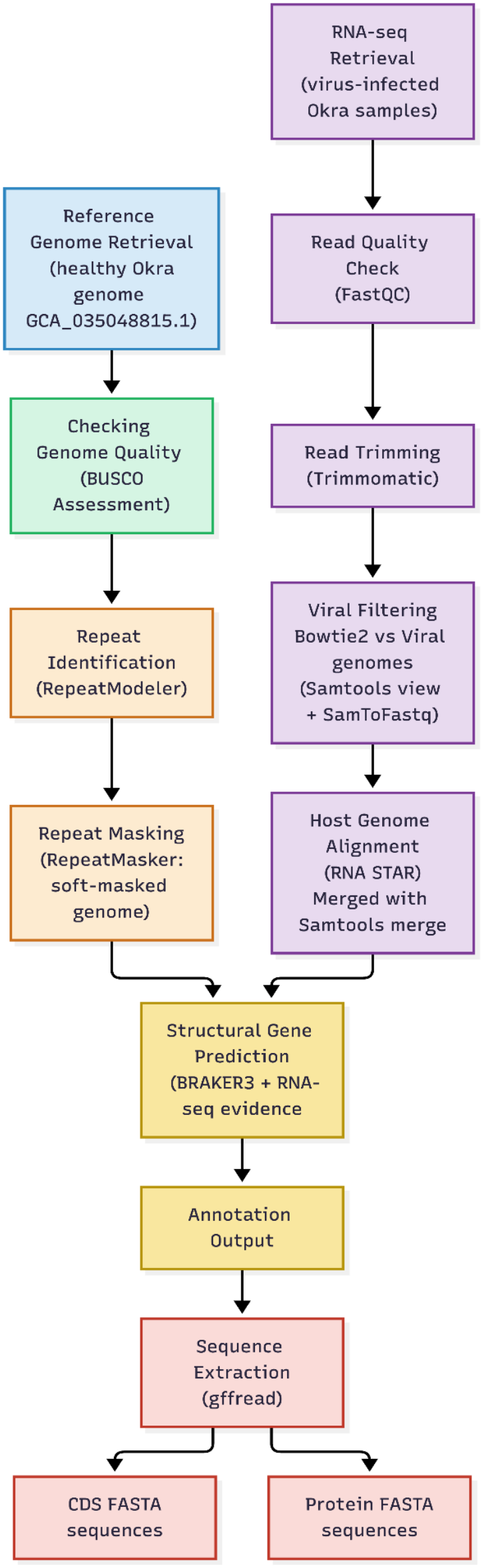
Genome Annotation Workflow

**Figure 2.**
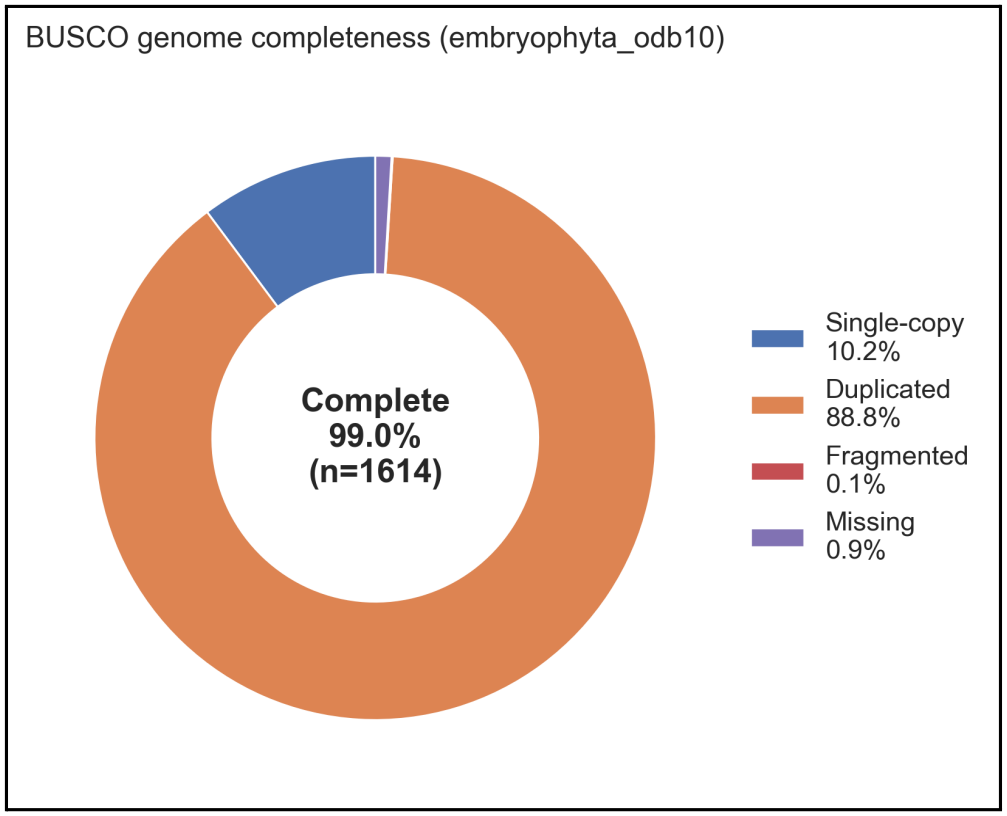
BUSCO genome completeness assessment of the WUR_AEscu_1 okra assembly

**Table 2.** BUSCO genome completeness assessment (embryophyta_odb10, n = 1,614)

| **BUSCO category** | **Count** | **Percentage** |
|---|---|---|
| Complete (C) | 1,598 | 99.0% |
| — Single-copy (S) | 165 | 10.2% |
| — Duplicated (D) | 1,433 | 88.8% |
| Fragmented (F) | 1 | 0.1% |
| Missing (M) | 15 | 0.9% |

The high proportion of complete BUSCO groups indicated substantial representation of conserved embryophyte orthologs in the reference assembly. The high duplicated BUSCO proportion (88.8%) is consistent with the allopolyploid nature of A. esculentus and the presence of homeologous gene copies in the haplotype-resolved assembly.

### 3.3. Repeat identification and masking

RepeatModeler was used to identify repetitive elements within the reference genome, followed by soft masking using RepeatMasker (v4.1.5, default mode, rmblastn 2.14.1+).

The input assembly comprised 78 sequences with a total length of 1,194,595,883 bp. A total of 657,834,435 bp (55.09%) of the assembly was masked as repetitive. Interspersed repeats accounted for 628,750,141 bp (52.66%), including 181,533 retroelements (19.23%) — predominantly LTR elements (154,146 elements; 17.42%), with Gypsy/DIRS1 (12.44%) and Ty1/Copia (4.89%) as the major LTR superfamilies. DNA transposons accounted for 79,588 elements (2.11%), rolling-circles for 13,309 elements (0.67%), and unclassified repeats for 1,127,846 elements (31.32%). Small RNAs, satellites, simple repeats and low-complexity regions collectively accounted for 0.64%, 0.13%, 0.98% and 0.32% of the assembly, respectively (Figure 3; Table 3).

**Figure 3.**
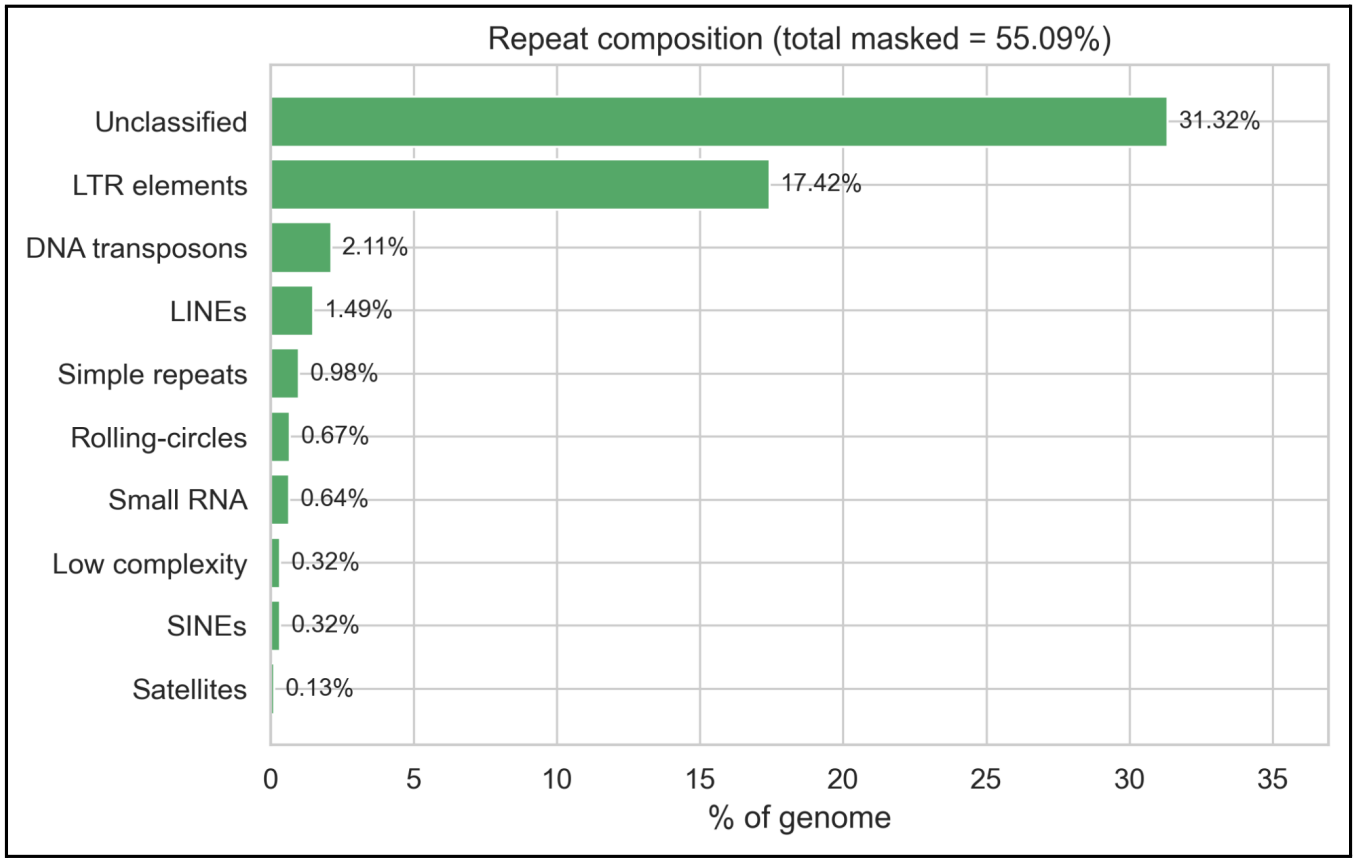
Repeat composition of the okra genome assembly identified by RepeatModeler and RepeatMasker. Total masked bases: 55.09%. Dominant classes include unclassified repeats (31.32%), LTR elements (17.42%), and DNA transposons (2.11%).

**Table 3.** Repeat annotation summary.

| **Parameter** | **Result** |
|---|---|
| Repeat identification tool | RepeatModeler (v2.0.5) |
| Repeat masking tool | RepeatMasker (v4.1.5; rmblastn 2.14.1+) |
| Masking approach | Soft masking |
| Input sequences | 78 |
| Total length analyzed | 1,194,595,883 bp |
| Bases masked | 657,834,435 bp (55.09%) |
| Total interspersed repeats | 628,750,141 bp (52.66%) |
| Retroelements | 181,533 elements; 229,577,331 bp (19.23%) |
| LTR elements | 154,146 elements; 208,012,074 bp (17.42%) |
| Gypsy/DIRS1 | 104,454 elements; 148,578,207 bp (12.44%) |
| Ty1/Copia | 47,332 elements; 58,394,374 bp (4.89%) |
| DNA transposons | 79,588 elements; 25,251,183 bp (2.11%) |
| Unclassified | 1,127,846 elements; 373,921,627 bp (31.32%) |
| Simple repeats | 231,694 elements; 11,752,208 bp (0.98%) |
| Low complexity | 66,269 elements; 3,853,491 bp (0.32%) |

The repeat-masked genome was subsequently used for BRAKER3 gene prediction.

### 3.4. RNA-seq-supported gene prediction

RNA-seq reads from virus-associated okra samples were aligned to the reference genome using STAR. The resulting alignments were used as transcriptomic evidence for BRAKER3 gene prediction (Figure 1).

BRAKER3 generated 118,224 predicted gene models and 194,565 transcript models across 74 scaffolds. Of the predicted genes, 106,506 were derived from AUGUSTUS and 11,718 from GeneMark.hmm3 (Figure 7). Alternative transcripts were present for 64,003 genes (54.1%), with a maximum of 24 transcripts observed for a single gene. A total of 1,212,150 CDS feature rows were present in the GTF annotation, reflecting the multi-exon structure of the predicted models. No duplicate gene identifiers were detected.

The distribution of transcripts per gene showed that 54,221 genes (45.9%) had a single transcript, 53,424 genes had two transcripts, 9,211 genes had three transcripts, and 1,144 genes had four transcripts, with a long tail of multi-transcript genes extending up to 24 transcripts (Figure 4). The reference assembly comprised 78 scaffolds, of which 74 contained at least one predicted gene model; the remaining four scaffolds contained no predicted gene models.

**Figure 4.**
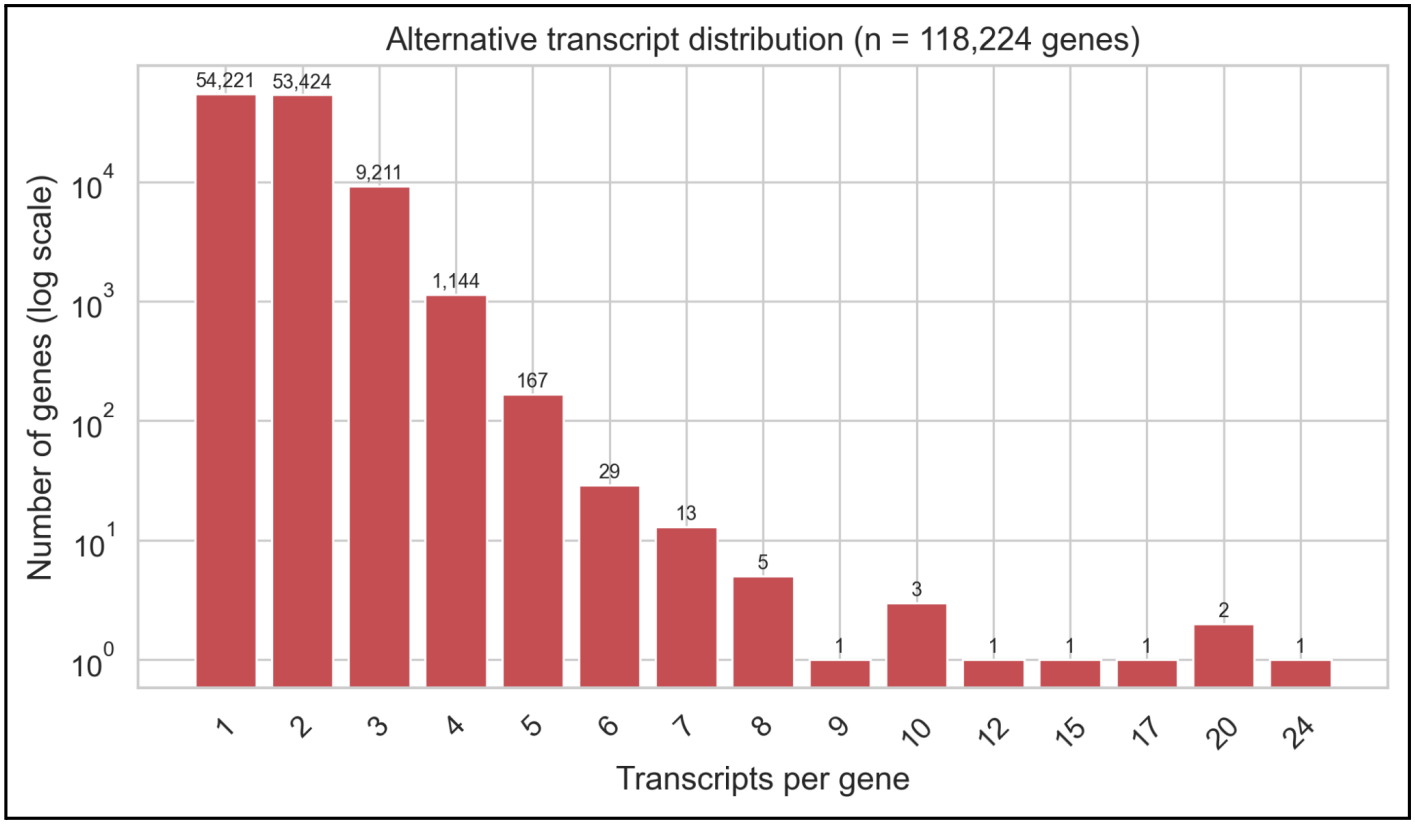
Distribution of transcript models per predicted gene in the BRAKER3 annotation (n = 118,224 genes; log-scale y-axis). 54,221 genes (45.9%) had a single transcript, whereas 64,003 genes (54.1%) had two or more transcripts, with a maximum of 24.

### 3.5. Predicted coding and protein sequence resources

The final gene annotation was processed using gffread to extract the corresponding coding DNA sequences and predicted protein sequences.

The final resource comprised:

- 118,224 predicted gene models.
- 194,565 predicted CDS sequences.
- 194,565 predicted protein sequences.
- 74 scaffolds represented in the annotation.

Each predicted transcript yielded exactly one spliced CDS and one translated protein sequence, consistent with the gffread extraction settings used.

The predicted coding sequences had a median length of 1,017 nt (IQR: 588–1,617 nt; 99th percentile: 4,980 nt), and the predicted proteins had a median length of 338 aa (IQR: 195–538 aa; 99th percentile: 1,659 aa). The close correspondence between CDS and protein length distributions is consistent with the one-CDS-per-transcript extraction performed using gffread (Figure 5). Across the 74 annotated scaffolds, the median number of predicted genes per scaffold was 1,632, with scaffold-level gene counts ranging from approximately 200 to over 3,200 genes (Figure 6).

**Figure 5.**
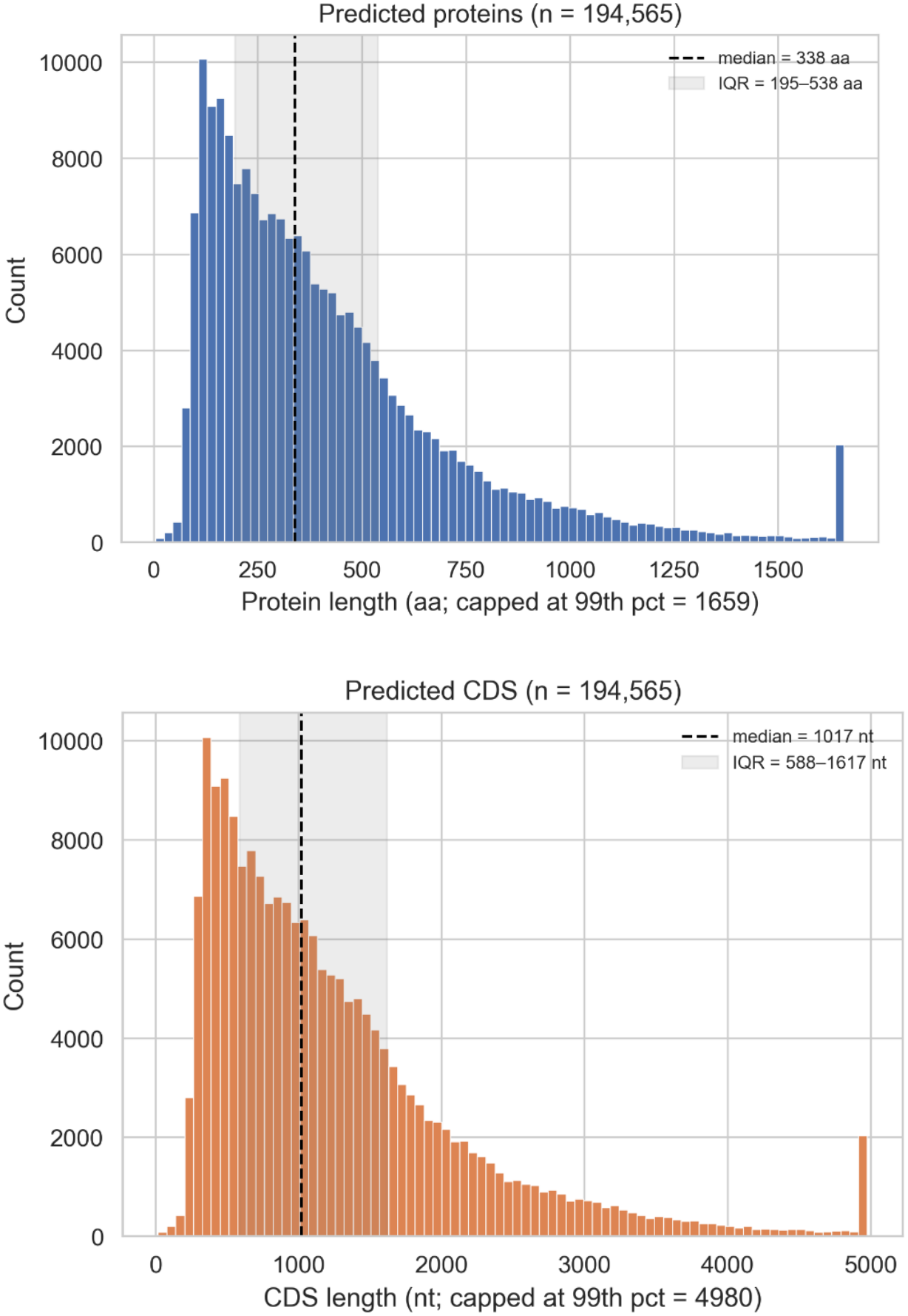
Length distributions of predicted proteins and coding DNA sequences (CDS). Left: protein length distribution (n = 194,565; median = 338 aa; IQR = 195–538 aa). Right: spliced CDS length distribution (n = 194,565; median = 1,017 nt; IQR = 588–1,617 nt).

**Figure 6.**
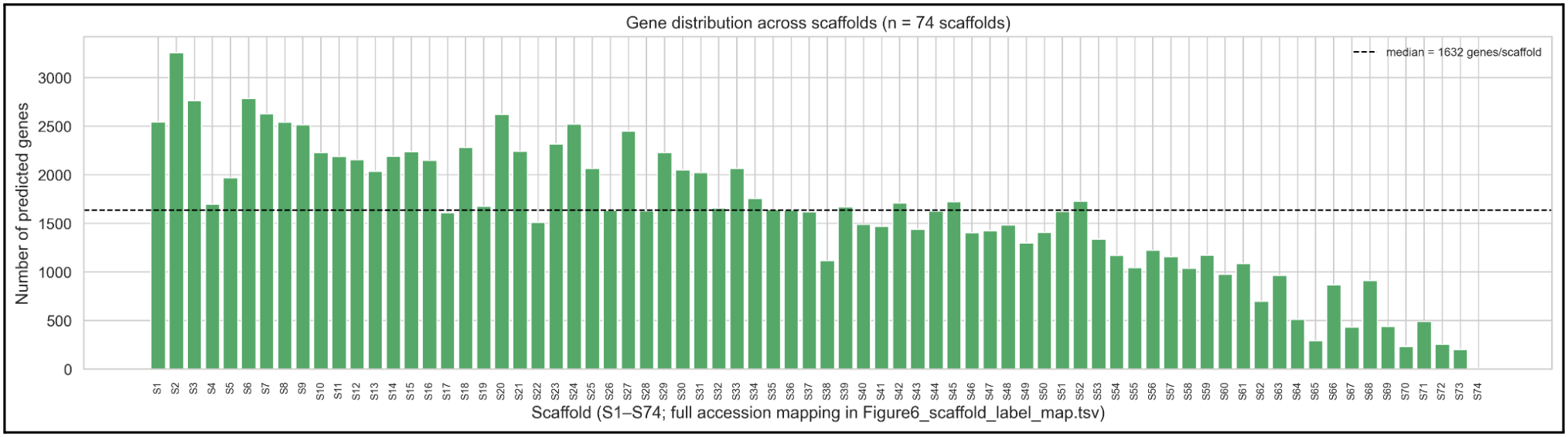
Distribution of predicted gene models across the 74 annotated scaffolds. Scaffolds are labeled S1–S74 in the order they appear in the BRAKER3 GTF; full scaffold accession mapping is provided in Figure6_scaffold_label_map.tsv. The dashed horizontal line indicates the median number of predicted genes per scaffold (1,632).

**Figure 7.**
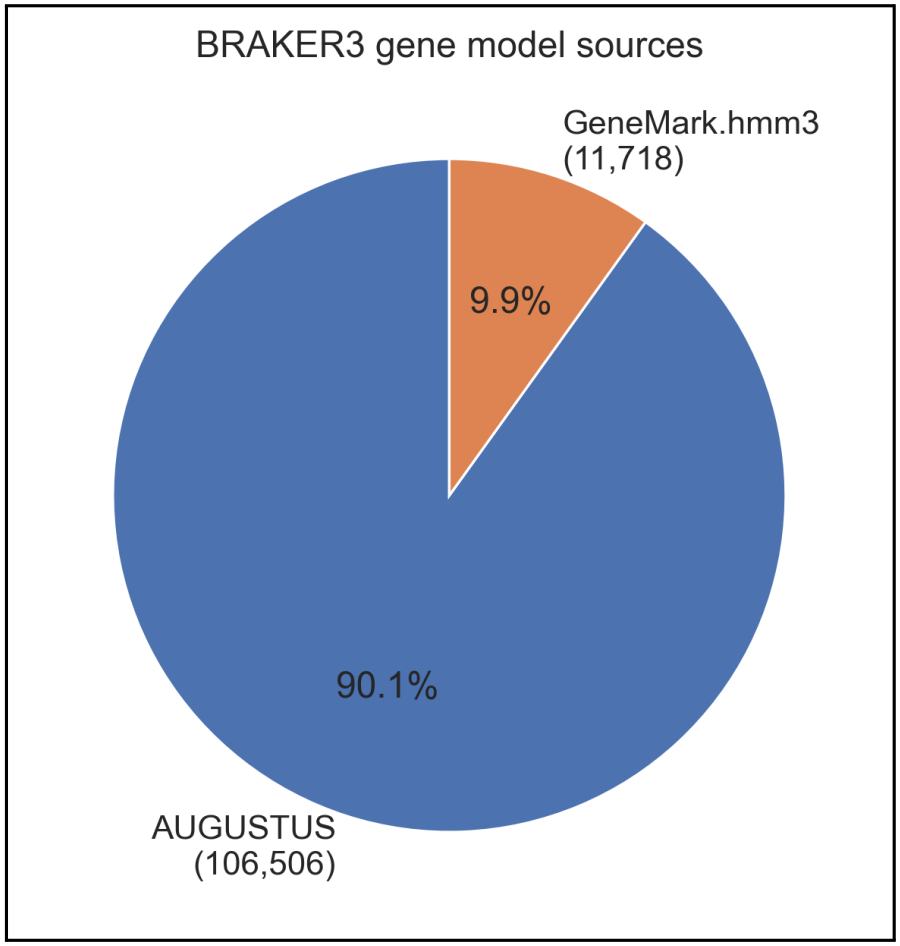
Source of predicted gene models in the BRAKER3 annotation. AUGUSTUS contributed 106,506 (90.1%) gene models and GeneMark.hmm3 contributed 11,718 (9.9%) gene models.

The predicted sequences were retained as FASTA files and linked to the corresponding gene identifiers. Table 4

**Table 4.** Summary of the generated annotation resource.

| **Resource** | **File format** | **Number of records** |
|---|---|---|
| Gene annotation | GFF3/GTF | 118,224 genes; 194,565 transcripts |
| Coding DNA sequences | FASTA | 194,565 |
| Predicted protein sequences | FASTA | 194,565 |
| Scaffolds represented | — | 74 |

## 4. Discussion

The present study provides a structural gene annotation resource for an existing okra genome assembly that was retrieved from NCBI. The main objective was to develop predicted gene models and corresponding coding and protein sequences using a repeat-aware and RNA-seq-supported annotation workflow.

The integration of genomic and transcriptomic evidence provides a useful strategy for structural gene prediction. In this study, the reference genome was first evaluated using BUSCO and processed for repeat identification and masking. RNA-seq alignment evidence was subsequently incorporated into BRAKER3 to support the identification of predicted gene structures.

The BUSCO assessment indicated 99.0% complete BUSCO groups in the reference genome. The high duplicated BUSCO proportion (88.8%) is consistent with the allopolyploid nature of Abelmoschus esculentus and the presence of homeologous gene copies in the haplotype-resolved assembly, although technical factors such as assembly redundancy may also contribute. Further investigation is required before assigning a specific biological explanation.

The repeat landscape was dominated by LTR retrotransposons (17.42%), particularly Gypsy/DIRS1 elements (12.44%), and unclassified repeats (31.32%). The high proportion of unclassified repeats reflects the typical limitation of de novo repeat libraries in plant genomes where many elements lack classified homologs in reference databases. Soft masking of 55.09% of the assembly was therefore an important preprocessing step before gene prediction.

The use of RNA-seq evidence derived from virus-associated okra samples provided transcriptomic support for gene prediction. Nevertheless, the resulting annotation should not be interpreted as a catalogue of genes expressed exclusively during viral infection. The absence of an appropriate healthy control dataset also prevents conclusions regarding infection-induced gene expression changes.

An important outcome of this study is the generation of predicted CDS and protein FASTA files associated with the annotated gene models. These resources provide a basis for subsequent sequence analysis, functional characterization, comparative genomics and structural bioinformatics studies.

The present resource is focused on structural gene annotation rather than comprehensive functional characterization. Consequently, predicted proteins that lack functional evidence or validated homolog-based descriptions are retained as uncharacterized or hypothetical protein sequences. Their biological functions require further investigation.

Read-level quantification and expression analysis were not included in this resource release and will be reported separately. The annotation files are intended to complement the existing okra genome assembly and facilitate its use in downstream research. The availability of consistent gene identifiers, annotation coordinates and corresponding sequence files will support reproducibility and reuse of the resource.

## 5. Limitations

This study has several limitations.

First, the gene annotation was generated using an existing genome assembly rather than a newly generated genome assembly. Therefore, the quality and completeness of the annotation remain dependent on the characteristics of the original reference genome.

Second, transcriptomic evidence was derived from virus-associated okra samples. The available data do not establish that all predicted genes are specifically induced by viral infection or are exclusively expressed under infected conditions.

Third, the present work focuses on structural gene annotation and sequence generation. Comprehensive functional annotation of the predicted proteome was not performed as part of this resource release.

Finally, the predicted protein sequences are computational outputs of gene models and should not be considered experimentally validated proteins.

## 6. Conclusion

This study presents an RNA-seq-supported structural gene annotation resource for an existing okra genome assembly. Through genome completeness assessment, repeat identification and masking, RNA-seq alignment and BRAKER3-based gene prediction, a set of 118,224 predicted gene models and their corresponding 194,565 CDS and 194,565 protein sequences were generated across 74 scaffolds.

The resulting annotation resource provides an additional genomic information layer for the existing okra reference assembly. By making the annotation files and predicted sequence datasets publicly accessible, this work aims to facilitate future genomic, comparative, functional and molecular investigations of Abelmoschus esculentus.

## 7. Data Availability

The original okra genome assembly is publicly available through NCBI under accession GCA_035048815.1. The RNA-seq datasets are available under BioProject accession PRJNA929665 in NCBI. The newly generated annotation and predicted sequence datasets will be provided to reviewers during evaluation and are available from the corresponding author upon reasonable request.

